# SHERLOCK: Scientific Hypothesis Exploration for Relations Learning Over Connected Knowledge

**DOI:** 10.64898/2026.12.01.770678

**Authors:** Ilya Tyagin, Aliaksandra Sikirzhytskaya, Michael Shtutman, Ilya Safro

## Abstract

Turning fragmented biomedical evidence into useful research hypotheses requires connecting scientific findings across sources with different identifiers, relationship semantics, and temporal coverage. We present SHERLOCK, a new generation system for biomedical hypothesis generation that integrates scientific literature, experimental observations, and curated knowledge into a shared evidence representation. Combining MEDLINE, PubChem BioAssay and other PubChem resources, and Open Targets, SHERLOCK reconciles entity identities while retaining alternative mappings, provenance, and temporal information. Its semantic graph distinguishes asserted relationships from supporting context, enabling heterogeneous evidence to inform a common framework for candidate ranking . The integrated graph contains 109 million nodes and 3.7 billion edges and more than doubles the scoreable vocabulary of the structured evidence configuration, from 1.67 million to 3.61 million entities. To support repeated scientific queries, SHERLOCK separates offline representation learning from inference over retained embeddings and bounded neighborhood samples. Batched inference reaches almost 9 thousand scored pairs per second on a single NVIDIA A100 GPU. Retrospective temporal evaluation using later PubChem BioAssay and Open Targets records shows that literature-enriched representations improve aggregate ranking across three predictor families, with benefits varying across evidence sources. The complete system maintains competitive ranking on the shared vocabulary, while an expert-selected drug–disease case study illustrates queries enabled by the expanded evidence base. SHERLOCK provides a foundation for biomedical discovery that connects heterogeneous data integration, large scale graph learning, and efficient hypothesis ranking.

## I. Introduction

Scientific discovery increasingly depends on connecting evidence that was collected independently, represented under different assumptions, and distributed across heterogeneous repositories. A researcher investigating a disease, for example, may need to prioritize thousands of chemical compounds for experimental testing or identify genes whose functions could explain the disease. Computationally, these tasks require ranking candidate relationships using evidence assembled from publications, experiments, and curated databases. Biomedical hypothesis generation (HG) supports this process by identifying plausible connections for subsequent expert assessment and experimental investigation [1]. Its usefulness depends both on the quality of the ranking model and on the evidence that the underlying data infrastructure makes available to that model.

This dependence makes hypothesis generation a consequential setting for data engineering. A missing identifier mapping can exclude an otherwise relevant candidate from every query. An incorrect mapping can combine evidence about distinct entities and introduce misleading training relationships. A graph that treats shared experimental context as an asserted relationship can change the meaning of the prediction task. Moreover, a historical evaluation can be compromised if its representation incorporates information that became available only after the prediction cutoff. These issues connect the construction of the evidence base directly to query coverage, prediction quality, and evaluation validity. They also connect biomedical discovery to the broader database problem of constructing useful knowledge bases from heterogeneous information and supporting inference over the resulting representations [2].

The sources considered in this work illustrate these challenges. MEDLINE provides publication records and abstracts describing scientific findings. PubChem organizes information about chemical compounds and includes BioAssay, a repository of experiments measuring biological activity. Open Targets provides structured evidence connecting drugs, genes, proteins, and diseases. A protein is a biological molecule that may participate in a disease mechanism and serve as a target for a drug; a gene provides the instructions for producing such a molecule. These resources capture complementary aspects of a possible connection: literature may describe a mechanism, an assay may report activity under particular experimental conditions, and a curated database may organize evidence connecting a biological target to a disease. Knowledge graphs provide a common setting for organizing these heterogeneous records [3], but their construction requires decisions about identity, granularity, and the meaning of each connection.

Consider a compound tested in an assay involving a particular protein. The compound’s participation in the assay establishes experimental context; an explicitly recorded activity result provides a different kind of evidence. A publication associated with the assay may mention additional genes or diseases without asserting a relationship between every pair of mentioned entities. Mapping all participants into one graph and connecting them indiscriminately would collapse these distinctions. Conversely, retaining only direct biological relationships would omit contextual information that could help interpret and rank candidate connections. The integration problem is therefore to make both assertions and context available while retaining their different roles.

Entity reconciliation introduces a related difficulty. Sources may refer to the same entity through different identifiers, while a single source identifier may have multiple accepted mappings into a shared vocabulary. Closely related objects must also remain distinguishable: a gene and its encoded protein are connected entities, not interchangeable identifiers for one object. Integration must preserve original identities and mapping alternatives while providing a common vocabulary for learning and querying. Existing biomedical graph frameworks have emphasized the importance of identifier harmonization, explicit provenance, and reusable construction workflows [4]. For hypothesis generation, these choices additionally determine which entities can participate in candidate ranking and which observations become training evidence.

Temporal information is equally important. An unrecorded relationship may reflect an experiment that has not been performed, an observation that has not been published, or evidence that has not yet reached a curated resource. Consequently, absence from a database does not establish that a relationship is false. Evaluating a ranking system against later evidence requires defining the historical information available to the system and the meaning of a later positive observation. Publication dates, experimental record dates, and database releases provide different views of availability. Preserving these distinctions is necessary for evaluating whether a system prioritizes relationships subsequently recorded by the sources, and for interpreting what such an evaluation establishes about discovery.

In our HG system AGATHA, we introduced a literature-based approach to this ranking problem using a large graph of biomedical concepts and textual evidence, graph embeddings, and a learned pair-scoring model [5]. Subsequent studies applied the approach with domain experts to specific scientific questions [6]–[8]. These studies demonstrated the usefulness of broad literature-based ranking and motivated extending the evidence base to experimental and curated resources. Such an extension changes both the available observations and the population of entities that can be queried. Incorporating PubChem and Open Targets therefore requires reconciling their identifiers and evidence models with the literature representation before their records can be used for learning and ranking.

In this paper, we introduce a new generation system SHERLOCK, which extends the AGATHA ranking framework with an integrated evidence base constructed from MEDLINE, PubChem, and Open Targets. Its design separates three representational concerns: identifying shared entities, recording relationships asserted by the sources, and retaining the records that support or contextualize those relationships. A shared entity registry links source identifiers while retaining original identifiers, accepted alternative mappings, and information about how the mappings were obtained. The semantic graph distinguishes entity nodes, relationship nodes, and source or context nodes. Several evidence records can support the same relationship, while contextual participation remains distinct from an asserted biological connection. Source records retain provenance and temporal information alongside the graph representation used for learning.

The resulting evidence base must also support repeated ranking queries at a cost substantially below that of constructing and learning from the full graph. SHERLOCK separates offline graph construction and representation learning from query execution. The offline pipeline produces embeddings, a canonical-term index, a neighborhood index, and a trained ranking model. At query time, the system resolves the requested entities and retrieves their embeddings together with bounded samples of neighboring graph context. These inputs support pair scoring without traversing the complete construction graph. Ranking a candidate list applies this operation across its members. This organization makes the costs of evidence construction, retained inference state, and recurring query execution explicit and allows them to be measured separately.

Evaluating the integrated system requires a corresponding separation of questions. Improvements on entities shared by two configurations measure changes in ranking quality within a common query population. An expanded vocabulary changes the population itself by enabling queries that a restricted configuration cannot answer. Evaluating only the intersection would omit this coverage benefit, whereas comparing different query populations without qualification would confound coverage with ranking quality. We therefore use controlled configurations to study the effect of literature-enriched representations on a shared vocabulary, report the vocabulary expansion of the complete system, and examine an expert-selected drug–disease case study involving queries outside the structured vocabulary. Retrospective temporal evaluation uses later records from PubChem BioAssay and Open Targets, with candidate types and historical relationship exclusions defined explicitly.

### Contributions

This work makes four contributions:

- **Integration of heterogeneous scientific evidence**. We describe a shared entity registry and evidence representation for MEDLINE, PubChem, and Open Targets. The design links identifiers across sources while retaining original identities, accepted alternative mappings, provenance, and distinctions between asserted relationships and supporting context.
- **A graph construction and ranking workflow**. We construct a semantic graph combining literature, experimental observations, and curated relationships, and describe the representation-learning and indexing workflow that makes this evidence available for candidate scoring. Offline construction is separated from query execution using retained embeddings and bounded neighborhood samples.
- **Temporal evaluation over experimental and curated records**. We define a retrospective evaluation using relationships recorded after the historical evidence cutoff in PubChem BioAssay and Open Targets. The protocol specifies candidate populations through entity types and excludes relationships already represented in the accepted historical evidence, supporting controlled comparisons across system configurations.
- **Empirical analysis of evidence integration**. We isolate the effect of literature-enriched embeddings across three predictor families and evaluate the complete integrated configuration separately. We characterize vocabulary coverage, source-dependent ranking behavior, construction and inference costs, and an expert-selected application case involving otherwise unsupported queries.

The integrated graph contains 109.1 million nodes and 3.7 billion edges. Its vocabulary of scoreable entities—entities available to participate in pair scoring—increases from 1.67 million in the structured-evidence configuration to 3.61 million in the integrated configuration (Table III). On the shared-vocabulary temporal benchmark with sampled candidate sets, literature enrichment improves aggregate ranking across all three predictor families, although gains are not uniform across evidence sources. The complete integrated configuration supports additional entities while achieving ranking performance between the structured and text-enriched configurations on that benchmark. These findings expose an important consideration for scientific data systems: broader evidence coverage, better ranking within an existing vocabulary, and efficient query execution are distinct objectives whose interaction must be evaluated explicitly.

## II. Related Work

### A. Biomedical Hypothesis Generation

Biomedical hypothesis generation (HG), also known as literature-based discovery (LBD), originates in Swanson’s observation that findings reported in separate scientific communities may imply a relationship that has never been stated explicitly [9]. This principle led to the *A*–*B*–*C* model: two disconnected concepts *A* and *C* may be linked through shared intermediate concept *B*. ARROWSMITH made this process accessible by ranking terms that connect two user-defined concepts using MEDLINE [10]. Later work expanded LBD beyond lexical overlap through semantic parsing, distributional representations, topic models, and graph analysis. These developments, and their use in drug discovery and repurposing, are reviewed in books [1], [11], and in surveys of classical, deep-learning, and LLM-based HG [12]–[14].

Early systems established two complementary directions that remain central today, namely, domain-specific and general HG systems. For example, KnIT extracts entities and relations from scientific text and applies graph diffusion to identify experimentally testable hypotheses, including previously unreported kinases potentially involved in p53 phosphorylation [15]. MOLIERE instead emphasizes generality: it constructs a multimodal network from the full MEDLINE corpus and biomedical vocabularies, retrieves literature around paths between arbitrary queried concepts, and applies topic modeling to characterize their potential connection [16]. These systems demonstrated that literature-scale computation could support real scientific investigation, but their outputs are query-specific explanations or topic structures rather than a common plausibility function for rapidly ranking large candidate sets.

Our predecessor general-purpose in-house HG system AGATHA [5] introduced such a ranking formulation. It represents MEDLINE-derived entities, semantic predicates, and textual context in a large graph, learns graph embeddings, and uses a transformer to rank biomedical term pairs. AGATHA-C and AGATHA-GP subsequently adapted this approach to rapidly evolving COVID-19 literature and human-in-the-loop expert analysis [17]. Recent HGCR [18] addresses a complementary limitation of learned rankings: their interpretation. It retrieves literature-grounded paths between biomedical concepts and uses them to generate explanations, with an AGATHA-based feedback mechanism that identifies unsupported semantic claims and refines the retrieved context. Together, this line of work progressed from broad literature exploration to scalable prediction and explanation. Its evidence base, however, remained centered on the literature. The vocabulary derived from literature does not directly represent the experimental assay records and curated drug, target, and disease relationships needed for the broader setting considered here.

A parallel line of work uses LLMs to formulate or assess scientific hypotheses. ResearchAgent [19] develops research ideas from a seed paper, an academic graph, and iterative feedback from reviewing agents; the AI co-scientist uses multiagent generation, debate, and evolution to produce hypotheses and research proposals, including experimentally evaluated biomedical examples [20]. Within biomedical LBD, SKiM-GPT [21] combines co-occurrence-based *A*–*B*–*C* retrieval with abstract filtering and LLM assessment of user-specified hypotheses, returning evidence-grounded explanations through a public interface. These systems expand the form and interpretability of generated hypotheses, but their scores depend on LLM prompts, retrieved document sets, or agent interactions. They have not been evaluated as reproducible rankers over the temporally frozen PubChem and Open Targets candidate sets considered here. Direct comparison would require controlling both retrieved evidence and the temporal knowledge available to the language model. Their scalability on one-to-many queries is also unclear.

### B. Biomedical Knowledge Graphs and Integrated Evidence

Biomedical knowledge graphs address this evidence integration problem from another direction. SPOKE connects 41 specialized databases through a typed ontology and supports recurring construction, graph queries, and interactive exploration [3]. PrimeKG [22] integrates 20 resources into a disease-centered graph designed for precision-medicine analyses, with extensive drug–disease indications, contraindications, and off-label-use relations. TxGNN [23] learns over PrimeKG to rank drug indications and contraindications, including zero-shot predictions for diseases with limited molecular information, and provides an expert-facing interface. These systems show that heterogeneous biomedical integration can support deployable prediction. Their scientific scope differs from general-purpose HG: SPOKE and PrimeKG primarily organize established structured knowledge, while TxGNN is optimized for drug–disease therapeutic relations. These systems cannot be evaluated directly on the broader and more heterogeneous query set used here without additional data integration and task reformulation.

### C. Temporal Prediction and Evaluation

Another recent line of work has also introduced time explicitly into HG. THiGER and THiGER-A learn hierarchical representations of evolving node-pair neighborhoods and use active curriculum learning to predict future links [24]. Hakken [25] extends this approach, combining temporal graph representations with a language model to predict one or more relation types. Hakken reports a researcher-facing interface used across seven academic and industrial organizations and follows selected predictions through wet-lab validation, confirming two previously undocumented interactions. It is therefore an important recent step toward practical HG. *However, the published system does not expose the joint PubChem BioAssay and Open Targets evidence model or the source-native candidate populations required for our evaluation*. Moreover, Hakken predicts relation labels for a supplied entity pair, whereas our task massively ranks candidates for a fixed endpoint. A controlled comparison would require aligning the available evidence, entity vocabulary, temporal boundary, and candidate population.

Verification and validation are unusually difficult for HG systems because an unobserved relation is neither necessarily false nor genuinely novel. Verification asks whether a generated hypothesis is reproducible and traceable to the evidence available at prediction time, whereas validation asks whether the system prioritizes scientifically meaningful future discoveries. Early LBD studies relied largely on reproducing a few canonical discoveries or on expert assessment, providing very limited evidence. Yetisgen-Yildiz and Pratt introduced a comparative evaluation methodology based on temporally partitioned literature [26], while our earlier work formulated large-scale validation as a candidate-ranking problem over thousands of held-out hypotheses and connected this retrospective benchmark to experimental validation in an expert-defined use case [27]. Temporal evaluation is scalable, but subsequent analysis has shown that later textual co-occurrence is a noisy surrogate for discovery and may reward relations with little scientific significance [28]. Dyport addresses part of this limitation by representing evolving biomedical knowledge and evaluating predicted relations according to their semantic, structural, and subsequent citation impact [29]. These studies motivate layered validation that combines temporal separation, large candidate sets, evidence provenance, and domain-relevant confirmation. Accordingly, we evaluate SHERLOCK against source-native, post-cutoff PubChem BioAssay and Open Targets associations, together with an expert-defined biomedical use case. Unlike evaluations based solely on later literature co-occurrence, these benchmarks directly test the experimental and curated drug-discovery relations that the deployed system is intended to support.

SHERLOCK connects these previously separate advances: the broad query scope of literature-based HG, the evidence semantics of integrated biomedical knowledge graphs, and the throughput required for repeated candidate ranking. It extends the AGATHA lineage by integrating abstract-level MEDLINE representations with PubChem BioAssay and Open Targets, reconciling source-native identities while preserving the distinction between asserted relations and their supporting contexts. It also separates billion-scale offline representation learning from bounded inference artifacts intended for deployment. Our claim is therefore not that existing systems are incapable of answering any overlapping biomedical question. Rather, none of their reported configurations supports evaluation across our complete, source-native query population without additional data integration and task reformulation. To isolate the benefit of the new evidence base from differences among algorithms, our controlled experiments compare AGATHA, GraphSAGE, and an endpoint MLP using aligned representations, training relations, candidate sets, and temporal cutoffs. This design evaluates the contribution required for general drug-discovery deployment without treating results obtained on different prediction tasks as directly comparable.

## III. Methods

### Pipeline Overview and Problem Formulation

SHERLOCK ranks plausible relationships between biomedical terms using an integrated collection of experimental, curated, and literature-derived evidence. From a user perspective, a query consists of two biomedical terms, or one term and a candidate set defined for a discovery task (e.g., one disease and many genes). For each term pair (*α, β*), the system returns a plausibility score ℋ_*θ*_(*α, β*)∈ [0, 1]; applying the same scoring function to a candidate set produces a ranked list for further investigation. Task categories determine possible term types and candidate populations.

The pipeline has three computational stages. Source records are first converted into a heterogeneous semantic graph *G*.

PyTorch-BigGraph (PTBG) then learns an embedding **e**(*x*) for every node *x∈ V* (*G*). Finally, SHERLOCK combines the embeddings of the two query terms with sampled neighboring graph context and produces their plausibility score:

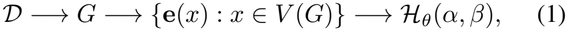

where *D* denotes the integrated source records. Figure 1 summarizes this flow. Dataset construction and graph embedding are performed offline; the ranking model operates on the resulting embeddings and sampled graph context.

**Fig. 1.**
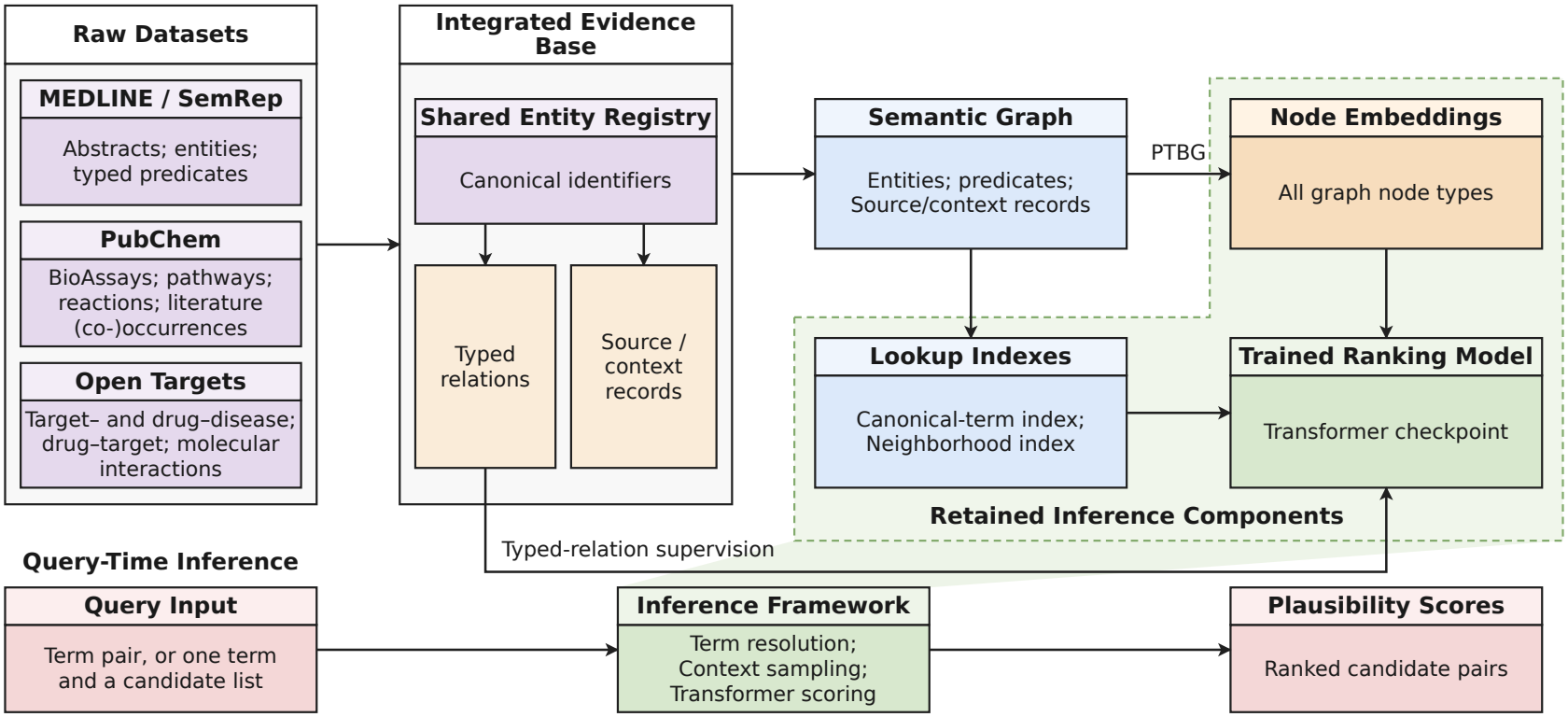
Evidence-integrated SHERLOCK pipeline. Raw MEDLINE, PubChem, and Open Targets datasets are processed into an integrated evidence base comprising a shared entity vocabulary, typed relations, and source or contextual records. These components form the semantic graph used to learn PTBG embeddings and construct the neighborhood index. Typed relations additionally supply training examples for the SHERLOCK ranker. The shaded components are retained for inference; the complete semantic graph and training examples are required only during offline construction and training.

### Integrated Evidence Model

SHERLOCK integrates three complementary source families. MEDLINE provides the broad literature context from which SemRep extracts semantic relations. PubChem contributes experimental observations through BioAssay, literature occurrences and co-occurrences, and pathway and reaction context. Open Targets contributes structured records for drugs, targets, diseases, phenotypes, and molecular interactions. Table I summarizes how these records contribute to the integrated graph.

**TABLE I.** Roles of the integrated evidence sources. BioAssay, Literature, Pathway, and Reaction are PubChem record collections.

| Source family | Evidence represented | Role in the semantic graph |
|---|---|---|
| MEDLINE and SemRep [30], [31] | Publications, biomedical concepts, and extracted se-mantic relations | Literature relations and publication context for their entities |
| PubChem [32]–[34] | BioAssay observations, literature records, pathways, and reactions | Recorded assay and co-occurrence relations together with experimental, publication, and process context |
| Open Targets [35] | Structured records for drugs, targets, diseases, phe-notypes, and molecular interactions with public ev-idence references | Typed relations linked to their evidence and provider records |

Each source is converted into three kinds of typed records. Entity records retain the source identifier, entity class, and available names. Relationship records identify a relationship type, its two endpoint roles, and the source record from which it was obtained. Source and context records represent publications, assays, pathways, reactions, and public evidence records together with the entities and relationships associated with them. This common model preserves the role of each record while allowing the sources to be processed together.

### Shared Entity Registry

The registry links source identifiers to a shared entity vocabulary through explicit database identifiers and controlled cross-references. Original identifiers remain attached to their registry entries, and each accepted link records how it was obtained. When an identifier has multiple accepted mappings, each alternative remains explicit.

Structural connections supplied by the sources, such as gene–protein links, enter the graph as relations between registry entities. The resulting vocabulary supports graph construction and exact term resolution at the query interface.

### Temporal Snapshot

Source records also retain the temporal information used to construct a common historical snapshot. Publication dates establish availability for literature evidence, source record dates establish availability for PubChem experimental and process context, and the Open Targets release identifies the state of that resource. The graph used for representation learning contains the relationships and context available through the end of 2023.

### Semantic Graph Construction

Figure 2 summarizes the connections among the graph’s three node classes. Entity nodes (*m*-nodes) represent registry entities and provide the terms accepted by the query interface. Relation nodes (*p*-nodes) represent typed binary relationships. For terms *α* and *β* connected by a relationship of type *r*, graph construction creates one relation node *p*_(*α,r,β*)_ and connects it to both entity nodes:

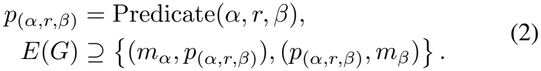

**Fig. 2.**
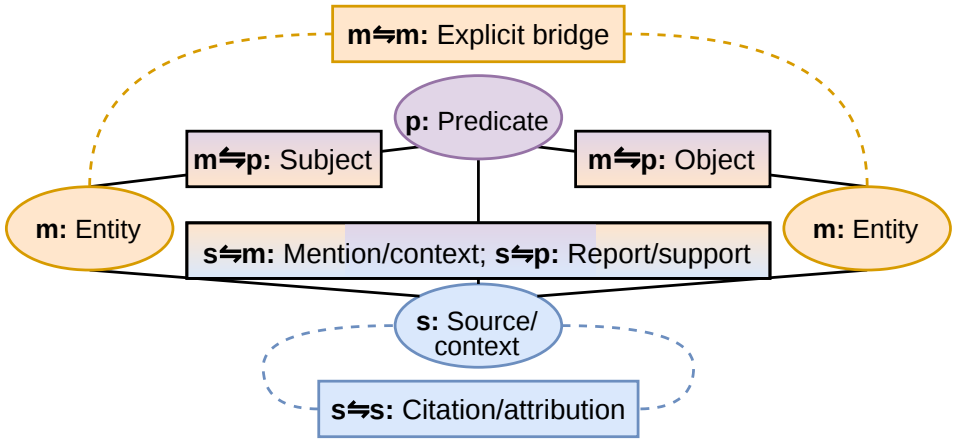
Semantic graph schema. Each relation node (*p*) connects its subject and object entity nodes (*m*). Source or context nodes (*s*) connect to recorded relations associated with them and to entities they mention, test, or contextualize. Solid lines show the cross-family connections illustrated here; dashed arcs denote optional within-family structural or attribution links retained only when explicitly recorded.

The relation identity retains its type and ordered endpoint roles even though the resulting semantic graph is undirected.

Source and context nodes (*s*-nodes) represent records such as publications, assays, pathways, reactions, and evidence provider records. An *s*–*p* edge links a recorded relationship to its source or evidence record. An *s*–*m* edge records that an entity is mentioned, tested, listed, or otherwise participates in that context. Entities connected to the same context are not treated as having a relationship unless the source records one explicitly.

For example, an active compound–target observation from BioAssay produces a relation node connected to the compound and target entities, and the assay node connects to that relation. The same assay node can connect to every tested compound and to declared targets or organisms as context. These contextual links represent the experimental record without turning every pair of assay participants into a relationship.

The graph also retains explicit connections within the entity node family, including gene–protein links supplied by the source data, and citation or attribution links between source nodes. Repeated observations can connect several source records to the same relation node.

The final graph is an undirected, unweighted network for embedding. Repeated graph coordinates collapse in this projection, while source tables retain their identifiers, roles, temporal information, and repeated evidence. For each PubChem literature query, we retain the highest-scoring 10% of eligible neighbor groups, with at least one group for every nonempty query. This bounds the co-occurrence topology while preserving its explicit publication evidence.

### Graph Representation Learning

The semantic graph brings heterogeneous records into one topology. PTBG converts that topology into features that can be compared and combined by the downstream ranker. PTBG learns a *d*-dimensional vector representation for every entity, relation, and source or context node in the semantic graph. For a node *a*, write this embedding as **e**(*a*) = (*h*_*a*,1_, *h*_*a*,2_, …, *h*_*a,d*_). The first coordinate, *h*_*a*,1_, is a learned scalar bias, while coordinates *h*_*a*,2_, …, *h*_*a,d*_ locate the node in the embedding space. For each edge type *ρ*, PTBG also learns a translation vector **t**_*ρ*_ = (*t*_*ρ*,1_, *t*_*ρ*,2_, …, *t*_*ρ,d*_). Its first component acts as a relation-specific additive bias, while its remaining components translate the geometric coordinates. For endpoint nodes *a* and *b*, the resulting score for an edge of type *ρ* is

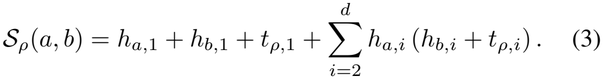

PTBG learns these node embeddings and edge-type transformations by contrasting observed graph edges with sampled alternatives. This decomposition is important for the downstream ranker: the first coordinate can encode broad connectivity information, while the remaining coordinates describe relation-transformed graph geometry.

Because the node bias can offer the downstream ranking model a shortcut associated with node connectivity, SHERLOCK sets the first coordinate of every input embedding to zero for a randomly selected 50% of training ranking groups. A single masking decision is shared by the observed term pair and all 55 of its alternatives, so the mask cannot identify the observed pair within the group. The complete PTBG embeddings remain available during validation and inference. This group-level intervention regularizes the ranker’s use of connectivity while preserving connectivity information in the learned representation.

### Ranking Plausible Term Pairs

At inference time, SHERLOCK represents a query using the two endpoint entities and bounded samples of their graph neighborhoods. This design transfers information from the complete semantic graph into a small input whose size does not grow with the graph.

For a query term *q* ∈ {*α, β}*, let *m*_*q*_ denote its entity node and let Γ(*q*) denote the graph nodes adjacent to *m*_*q*_ in the predictor topology. These neighbors are predominantly predicate nodes but may include explicitly retained entity–entity structural bridges. SHERLOCK removes all neighbors shared by the two endpoints and samples at most 15 nodes from each exclusive neighborhood:

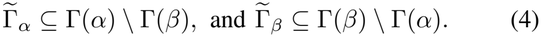

The corresponding neighborhood-context embeddings are 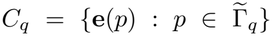 . During training, an independent relative cardinality is drawn for each endpoint side. Each endpoint-side draw is shared by the observed pair and all 55 alternatives in its ranking group, although their absolute context counts can differ according to neighborhood availability. Validation and inference use the maximum available context up to 15 neighboring nodes per side. The endpoint and context embeddings form one unordered collection, which SHERLOCK transforms into a plausibility score:

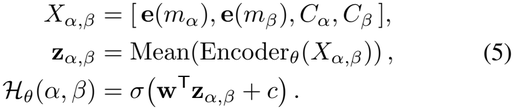

Here, *X*_*α,β*_ is the collection of query-term and sampled-context embeddings supplied to the transformer encoder; **z**_*α,β*_ is the mean-pooled encoder output; **w** and *c* are the learned output weight vector and bias; *σ* is the logistic sigmoid; and *θ* denotes the model parameters, including the encoder and output layer. The resulting ℋ_*θ*_(*α, β*) *∈* [0, 1] is the plausibility ranking score for the term pair.

Each embedding is first projected into the model space and then processed by a four-layer transformer encoder with 16 attention heads, a 1,024-dimensional feedforward layer, and dropout of 0.1. The encoder uses no positional or endpoint-role encoding, and mean pooling therefore makes the score invariant to the ordering of the sampled context and to exchanging the two query terms. All configurations use 512-dimensional PTBG embeddings and the same ranker architecture.

SHERLOCK is trained with a margin ranking objective that compares each observed term pair with 55 sampled alternatives: 20 role-compatible subject corruptions, 20 role-compatible object corruptions, and 15 globally sampled random pairs. All alternatives exclude known positive pairs and serve as optimization contrasts. For an observed pair (*α, β*), let *N*_*α,β*_ denote its 55 alternatives. Its margin ranking loss is

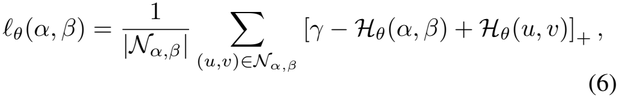

where [*x*]_+_ = max(0, *x*) and the margin *γ* is 0.1. Training averages this loss over the observed pairs in each batch.

Predicate categories define the allowed endpoint types, sampling pools, and evaluation scope, while the ranker learns one shared term-pair plausibility function across these categories.

## IV. Evaluation

### Evaluated System Configurations

We evaluate the three SHERLOCK configurations summarized in Table II. *Structured* SHERLOCK uses structured evidence throughout. *Text-enriched* SHERLOCK replaces only its PTBG embeddings with aligned embeddings learned from the text-augmented graph, so its comparison with Structured SHERLOCK isolates the effect of literature-derived embedding context. *Integrated* SHERLOCK additionally expands the vocabulary, predicate neighborhoods, and ranking supervision with text-derived evidence.

**TABLE II.** SHERLOCK configurations and graph scale. S and TM denote structured and text-mined evidence, respectively; PTBG edge counts are undirected, and scoreable entities are predicate-active terms available to the ranker.

|  | Structured | Text-enriched | Integrated |
|---|---|---|---|
| PTBG evidence | S | S+TM | S+TM |
| Neighborhoods | S | S | S+TM |
| Supervision | S | S | S+TM |
| PTBG nodes | 13.2M | 109.1M | 109.1M |
| PTBG edges | 285.1M | 3.7B | 3.7B |
| Scoreable entities | 1.67M | 1.67M | 3.61M |

For vocabulary coverage, we call a term scoreable when its canonical entity occurs in the accepted predicate sampling universe and has a retained representation for pair scoring. We count each canonical entity once and group it by its accepted entity class. Text-enriched SHERLOCK uses the same scoreable vocabulary as Structured SHERLOCK and differs in its aligned PTBG embeddings; Integrated SHERLOCK expands that vocabulary.

Our previous HG system AGATHA cannot cover the complete drug-discovery evaluation because its literature-derived vocabulary does not contain many entities introduced through PubChem and Open Targets. AGATHA can score a pair only when both terms have graph representations; unresolved entities therefore produce no prediction or rank. Restricting evaluation to the small vocabulary intersection would exclude the expanded query coverage that is central to SHERLOCK and yield an unrepresentative benchmark. We instead compare predictor configurations within a common vocabulary using identical queries and candidate sets.

### Temporally Held-Out Subdomain Recommendation

We evaluate hypothesis generation through subdomain recommendation, in which SHERLOCK ranks candidate term pairs within biologically coherent drug discovery tasks. A source native subdomain is defined by a PubChem BioAssay or Open Targets predicate together with its subject and object roles. The benchmark contains 17 subdomains, each defined by a predicate from PubChem BioAssay or Open Targets. For aggregate reporting, these are consolidated into five biological endpoint families: PubChem BioAssay, which includes assay activity and cell-line activity, and the Open Targets drug–disease, target–disease, drug–target, and molecular interaction families. The two PubChem relation groups are also shown separately in the detailed results to expose their different behavior.

#### Positive samples

All graph embeddings and ranking-model inputs use evidence available through 2023. Evaluation positives comprise active PubChem BioAssay relationships deposited in 2024–2025 and relationships present in Open Targets release 26.03 but absent from release 23.12. We retain only canonical entity pairs that do not occur in the accepted historical relation union. After applying these eligibility criteria, we retain at most 1,000 queries for each predicate supplied by PubChem BioAssay or Open Targets and retain all available queries for predicates with fewer than 1,000. This stratified cap prevents highly prevalent relation types from dominating the evaluation. *Candidate Sets*. Each positive is ranked with 20 type-compatible comparison pairs formed by replacing one endpoint at a time: 10 replace the subject and 10 replace the object. Pairs observed in the historical or held-out evidence are excluded, and the same candidate lists and ordering are used for every evaluated system.

### Evaluation Metrics

For each query, reciprocal rank is the inverse rank of the later-observed positive among its 21 candidates, and mean reciprocal rank (MRR) averages this value over queries. MRR is the primary measure because it directly reflects how early a supported relationship appears in a recommendation list. Within each of the five endpoint families, MRR averages reciprocal rank over the retained queries; macro-MRR is the unweighted mean of these five family-level values. We additionally report candidate-level ROC AUC by pooling the labeled candidates within each detailed reporting group. Because every system receives identical query groups and candidate ordering, differences between Structured and Text-enriched SHERLOCK are interpreted as paired representation effects. We also evaluate the fixed models on the complete set of 305,920 eligible queries that every compared system can represent. This second cohort tests whether the aggregate representation result depends on the cap applied separately to each predicate in the primary evaluation.

### Supporting Architecture Comparison

We repeat the structured-versus-text-enriched representation comparison with two supporting predictors. A two-layer endpoint MLP scores the Hadamard product [36] of the two fixed PTBG term embeddings without graph message passing or sampled predicate context. A conventional two-layer mean GraphSAGE [37] encoder propagates the same PTBG inputs over the structured entity–entity message graph before applying a symmetric dot-product decoder. Within each predictor family, the two configurations share training examples, typed corruptions, optimization procedure, and frozen evaluation candidates; only their aligned PTBG input embeddings differ. All predictors are evaluated on the same fixed subdomain-recommendation cohort. This comparison tests whether literature-enriched embeddings provide useful information outside the SHERLOCK ranking model and whether additional graph context provides further signal.

#### A. Why Hypothesis Generation Requires More Than LLM Prompting

Why build a dedicated hypothesis generation system when we could simply ask an LLM to suggest promising biomedical connections? This question becomes particularly relevant as LLMs demonstrate increasingly strong capabilities in scientific reasoning and literature synthesis. Systems such as ResearchAgent and Co-Scientist demonstrate the potential of combining these capabilities with retrieval, iterative refinement, and scientific evaluation [19], [20]. The task addressed by SHERLOCK, however, also requires constructing and querying a consistent evidence base across millions of entities and heterogeneous source records. An LLM can participate in this workflow, but prompting alone does not specify the entity identities, evidence semantics, candidate population, or temporal boundaries required to make its outputs comparable and scientifically assessable.

##### The first requirement is *evidence integration*

A literature passage, an experimental assay result, and a curated association represent different kinds of observations. For example, a compound’s presence in an assay establishes that it was tested; an explicit activity record supports a more specific relationship. Likewise, a gene and its encoded protein may be closely related without being interchangeable entities. These distinctions must remain consistent across records, queries, and training examples. Retrieval-augmented generation can provide an LLM with relevant passages or database records, but the retrieval pipeline still requires identifier reconciliation, relationship definitions, and rules for handling ambiguous mappings and repeated evidence. Increasing the amount of retrieved text does not by itself establish these rules. SHERLOCK makes them part of the shared registry and evidence representation used throughout the pipeline.

##### The second requirement is *ranking over an explicit candidate population*

Given an entity and a set of eligible candidates, the system must resolve the requested identifiers, identify unsupported queries, and apply a common scoring procedure to the supported pairs. Producing a short list of plausible suggestions does not establish how those suggestions compare with the remaining candidates. LLMs can be configured as pointwise, pairwise, or listwise rankers, but such configurations require explicit choices about candidate enumeration, evidence retrieval, prompt construction, score aggregation, and evaluation. Their effectiveness must be measured on the same candidate populations and under the same evidence restrictions as other ranking methods. A persuasive explanation or a numerical confidence value is insufficient to establish ranking quality.

##### The third requirement is *control over historical information*

Our retrospective evaluation asks whether evidence available at a specified cutoff can prioritize relationships recorded later. Restricting retrieved documents to that cutoff does not necessarily restrict information already encoded in an LLM’s parameters. Similarly, an instruction to disregard later knowledge does not establish that the model has done so. Research on effective knowledge cutoffs further shows that a model’s temporal coverage can vary across resources and differ from its reported cutoff [38]. A temporally valid comparison must therefore consider pretrained knowledge, external retrieval, identifier mappings, and model selection together. For SHERLOCK, the source snapshot, graph construction, learned representations, and ranking checkpoint are explicit components of this evaluation boundary.

#### The fourth requirement is *computational efficiency across repeated queries*

Scientific exploration may involve scoring a huge number of candidate pairs for multiple diseases, compounds, or targets. This can quickly become extremely expensive. An LLM-based implementation must account for the cost of retrieving evidence and processing it across that workload, including the effects of batching, caching, and repeated reasoning. SHERLOCK amortizes graph construction and representation learning offline and scores each pair using retained embeddings and bounded neighborhood samples. This provides a concrete execution strategy whose latency, throughput, and memory requirements can be measured. The relative quality and cost of an LLM ranker remain empirical questions requiring matched workloads; they cannot be inferred from a small number of successful prompted examples.

These requirements also identify opportunities for combining the approaches. LLMs could assist with relation extraction, propose identifier mappings for verification, translate user questions into candidate-ranking tasks, or explain selected results using retrieved evidence. Such extensions would build on the integrated evidence base and its evaluation protocol. The contribution of SHERLOCK is the data and ranking infrastructure needed to support broad, explicitly defined scientific queries, including queries in which an LLM supplies part of the reasoning or user interaction.

## V. Results

### Scoreable Vocabulary Coverage

We first measure how evidence integration changes the vocabulary available for pair scoring. Table III compares the exact scoreable vocabularies of Structured and Integrated SHERLOCK using the canonical entity categories defined in the registry. Text-enriched SHERLOCK shares the Structured vocabulary and differs in its aligned PTBG embeddings.

**TABLE III.** Scoreable vocabulary of Structured and Integrated SHERLOCK by canonical entity category. Text-enriched SHERLOCK shares the Structured vocabulary. Added by integration is the exact set difference. The seven principal categories cover 99.58% of the Integrated vocabulary; Residual includes all other accepted classes.

| Term category | Structured | Integrated | Added by integration |
|---|---|---|---|
| Chemicals | 1.61M | 2.94M | +1.34M |
| Genes, proteins, and sequences | 42.3K | 179.7K | +137.4K |
| Diseases and phenotypes | 14.0K | 96.1K | +82.1K |
| Organisms and populations | 0 | 294.8K | +294.8K |
| Anatomy and cell lines | 1.5K | 23.1K | +21.7K |
| Biological processes and functions | 110 | 24.1K | +24.0K |
| Procedures and devices | 0 | 35.3K | +35.3K |
| Residual classes | 3.6K | 15.3K | +11.7K |
| **Total** | **1.67M** | **3.61M** | **+1.94M** |

The Integrated vocabulary contains 3.61 million scoreable terms, an increase of 1.94 million over the 1.67 million Structured vocabulary. Chemicals account for the largest absolute increase at 1.34 million terms. The integration also adds 294.8 thousand organisms and populations, 137.4 thousand genes, proteins, and sequences, and 82.1 thousand diseases and phenotypes. The Structured graph contains 4,187 organism context nodes, but none participates in its predicate sampling universe; literature evidence makes 294.8 thousand organism and population terms available for pair scoring. Additional gains appear in anatomy and cell lines, biological processes and functions, and procedures and devices. The expansion therefore covers the principal entity categories used to connect literature, experimental records, and curated relationships.

### Subdomain Recommendation Performance

We first evaluate the three SHERLOCK configurations on the shared vocabulary subdomain recommendation cohort. Table IV reports query-local MRR and pooled candidate-level ROC AUC for the two PubChem relation groups and four Open Targets endpoint families.

**TABLE IV.**
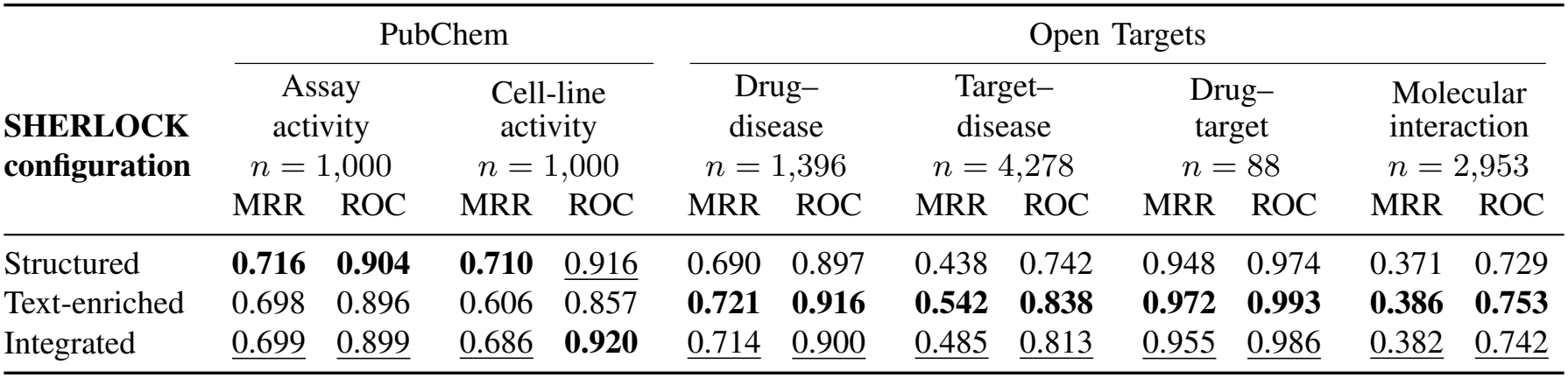
Performance on the post-2023 prospective benchmark. Each reporting group shows query-local MRR and pooled ROC AUC. Bold and underlined values are the best and second best result, respectively, within each metric and group.

| **SHERLOCK configuration** | PubChem |  |  |  | Open Targets |  |  |  |  |  |  |  |
|  | Assay activity |  | Cell-line activity |  | Drug–disease |  | Target–disease |  | Drug–target |  | Molecular interaction |  |
|  | *n* = 1,000 |  | *n* = 1,000 |  | *n* = 1,396 |  | *n* = 4,278 |  | *n* = 88 |  | *n* = 2,953 |  |
|  | MRR | ROC | MRR | ROC | MRR | ROC | MRR | ROC | MRR | ROC | MRR | ROC |
|---|---|---|---|---|---|---|---|---|---|---|---|---|
| Structured | **0.716** | **0.904** | **0.710** | 0.916 | 0.690 | 0.897 | 0.438 | 0.742 | 0.948 | 0.974 | 0.371 | 0.729 |
| Text-enriched | 0.698 | 0.896 | 0.606 | 0.857 | **0.721** | **0.916** | **0.542** | **0.838** | **0.972** | **0.993** | **0.386** | **0.753** |
| Integrated | 0.699 | 0.899 | 0.686 | **0.920** | 0.714 | 0.900 | 0.485 | 0.813 | 0.955 | 0.986 | 0.382 | 0.742 |

The controlled representation comparison shows an aggregate improvement from text enrichment. Across the five endpoint families, macro-MRR increases from 0.632 for Structured SHERLOCK to 0.654 for Text-enriched SHERLOCK, a difference of +0.022. Text enrichment improves MRR in all four Open Targets families, with the largest increase for target–disease relationships, whereas Structured SHERLOCK is higher in both PubChem groups on the capped cohort. The small drug–target cohort produces uniformly high MRR and should not be used to generalize the ordering of the configurations. These results indicate that literature-derived graph context is useful for several curated relationship families, but its contribution is not uniform across evidence sources.

### Performance of Integrated SHERLOCK

Integrated SHERLOCK changes the evidence base, vocabulary, graph topology, and ranking model supervision together, so we interpret it as a complete package, which goes beyond the representation ablation. Its MRR sits between the structured and text-enriched configurations in every detailed reporting group. Across the five endpoint families, Integrated SHERLOCK achieves a macro-MRR of 0.646, compared with 0.632 for Structured SHERLOCK and 0.654 for Text-enriched SHERLOCK. The integrated system preserves competitive recommendation quality on queries scoreable by all three configurations, although it does not maximize performance on this controlled cohort. The expanded Integrated SHERLOCK vocabulary also broadens the scope of supported queries: it contains 3.61 million scoreable entities, compared with 1.67 million in the shared structured vocabulary. This expansion enables evaluation of 18 expert-selected compound–HAND relationships that cannot be scored with the shared structured vocabulary. The case study section examines these relationships as application evidence, separately from the current quantitative subdomain benchmark.

### Representation Effect Across Predictors

For each supporting predictor, we compare the Structured and Text-enriched configurations to test whether the representation effect extends beyond SHERLOCK. Table V reports the five-family macro-MRR by predictor family. Text enrichment increases macro-MRR for all three predictor families: by 0.022 for SHERLOCK, 0.059 for GraphSAGE, and 0.047 for the endpoint MLP. Both supporting predictors improve in every endpoint family, while SHERLOCK retains the source-dependent pattern observed in the primary analysis. The consistent aggregate direction shows that text-enriched PTBG embeddings remain useful outside the SHERLOCK ranking model. The endpoint MLP uses term embeddings alone, GraphSAGE adds message passing, and SHERLOCK performs best while also using sampled predicate neighborhoods.

**TABLE V.** Macro-MRR across five biological endpoint families by predictor family. Values in parentheses are text-enriched minus structured MRR.

| Predictor | Structured | Text-enriched (Δ) |
|---|---|---|
| SHERLOCK | 0.632 | 0.654 (+0.022) |
| GraphSAGE | 0.511 | 0.570 (+0.059) |
| Endpoint MLP | 0.466 | 0.513 (+0.047) |

The aggregate result also holds on the complete shared cohort of 305,920 queries. Text enrichment increases macro-MRR by +0.032 for SHERLOCK, +0.039 for GraphSAGE, and +0.025 for the endpoint MLP. Within SHERLOCK, text enrichment improves all four Open Targets groups, leaves assay activity essentially unchanged (Δ = *−*0.001), and remains lower for cell line activity.

## VI. Application Case Study

### HIV-associated Neurocognitive Disorder (HAND) Relationship Panel

The evaluated HAND panel contains 18 compound–HAND queries that are scoreable by Integrated SHERLOCK: 7 post-cutoff relationships, 8 pre-cutoff relationships, and 3 biologically implausible controls. We refer to these groups as post-cutoff literature supported, pre-cutoff literature supported, and expert negative control relationships, respectively.

HAND was selected as an application domain because neurocognitive impairment remains an important complication of HIV despite effective antiretroviral therapy, while its pathogenesis spans multiple potentially druggable processes, including persistent neuroinflammation, oxidative injury, synaptodendritic dysfunction, altered neurotransmission, and neurovascular and metabolic mechanisms [39]. This mechanistic breadth also makes HAND suitable for evaluating non-obvious drug-repurposing hypotheses across therapeutic areas. Expert selection therefore emphasized compounds with diverse original indications and mechanisms, including neuronal, inflammatory, metabolic, vascular, and host-directed pathways, while avoiding a panel dominated by a single drug class or obvious HAND-associated mechanism.

### Query Coverage and Available Graph Evidence

The HAND entity (UMLS: C4285693) is absent from the shared evaluation vocabulary used by Structured SHERLOCK and Text-enriched SHERLOCK, so neither configuration can resolve any of the 18 requested term pairs.

The HAND entity is represented only through the text-mining component of the integrated graph: it is absent from the PubChem and Open Targets components, and all of its adjacent predicate nodes originate from SemRep. The 18 scoreable compounds are represented as PubChem CID entities. None of the requested compound–HAND pairs appears as a direct predicate, so the model must combine evidence learned separately around HAND and each compound, not via a stored relationship.

### Ranking Against Unknown Candidates

We first compare the 18 relationships with compound–HAND pairs formed from 100 PubChem compounds sampled from the same endpoint class. These unknown pairs use compounds of the same endpoint type, analogous to the alternatives used during ranking model training. Integrated SHERLOCK places the expert-selected relationships above this background in over 99% of pairwise comparisons.

The aforementioned unknown candidates of the same type do not account for compound connectivity. We therefore also compare each requested relationship with 100 unknown compound–HAND relationships matched approximately to the requested compound’s graph degree, which asks whether a candidate remains unusual among compounds with similar graph connectivity. Table VI reports group average scores from the retained Integrated SHERLOCK configuration. Both literature-supported groups remain above their degree-matched unknown backgrounds, with mean margins of +0.065 and +0.054 for the post-cutoff and pre-cutoff groups. The three expert negative controls fall below their matched background, with a mean margin of *−*0.062. This separation illustrates candidate prioritization behavior in the HAND panel showing that the SHERLOCK system learns non-trivial signals beyond degree connectivity and has the potential to assist domain experts in drug discovery process.

**TABLE VI.** Integrated SHERLOCK scores relative to candidate-specific degree-matched unknown controls. Each value is an average across the relationships in that expert-defined group.

| Group | Score | Control | Δ |
|---|---|---|---|
| Post-cutoff supported (*n* = 7) | 0.471 | 0.406 | +0.065 |
| Pre-cutoff supported (*n* = 8) | 0.538 | 0.485 | +0.054 |
| Expert controls (*n* = 3) | 0.440 | 0.501 | −0.062 |

### Expert Interpretation of Selected Relationships

Representative queries illustrate how the panel captures distinct forms of drug-repurposing rationale and supporting biomedical evidence. The levetiracetam–HAND relationship illustrates repurposing of an established antiepileptic drug toward HIV-associated neuronal network dysfunction. HIV Tat has been implicated in synaptic dysfunction and neurotoxicity, and a 2024 study in inducible Tat-transgenic mice showed that levetiracetam attenuated abnormal excitatory transmission, preserved long-term potentiation, reduced seizure susceptibility, and prevented cognitive impairment [40]. Thus, the later evidence directly connected modulation of neuronal excitability with a potential HAND intervention.

The 2-PMPA–HAND query represents a complementary target-centered mechanism. 2-PMPA inhibits glutamate carboxypeptidase II (GCPII), increasing the neuropeptide N-acetyl-aspartyl glutamate (NAAG) and thereby linking glutamatergic regulation with synaptic function. In EcoHIV-infected mice, work published after the model cutoff showed that 2-PMPA markedly increased NAAG, reversed deficits in recognition memory, associative learning, and social behavior, and restored synaptic density and dendritic structure [41]. This provides direct preclinical support for GCPII inhibition as a therapeutic strategy for HIV-associated cognitive dysfunction. The ramipril–HAND connection broadens the panel beyond primarily neuronal and inflammatory pharmacology. Ramipril is an antihypertensive ACE inhibitor included among agents classified as blood-brain-barrier penetrating, making the query an example of repurposing from cardiovascular medicine through a neurovascular mechanism. A 2024 retrospective study in people with HIV associated exposure to BBB-penetrating ACE inhibitors with a reduced incidence of dementia, and a subsequent 2026 analysis specifically found lower incident HAND after propensity-score matching among individuals exposed to BBB-penetrating rather than non-penetrating ACE inhibitors [7] [42]. Because these studies evaluated the drug class rather than ramipril individually, they support the biological rationale for the query but do not establish a ramipril-specific therapeutic effect.

The pre-cutoff relationships provide mechanistically well-defined reference points. Dimethyl fumarate had already been shown to suppress HIV replication and macrophage-mediated neurotoxicity while enhancing antioxidant responses, directly connecting an immunomodulatory drug to processes implicated in HIV-associated neuronal injury [43]. MCC950 represents a different inflammatory mechanism: pharmacological inhibition of the NLRP3 inflammasome in gp120-transgenic mice reduced microglial inflammation and neuronal injury and restored impaired neurocognitive function [44].

The expert negative controls address a different biological question. They were intended to lack a convincing HAND-specific therapeutic relationship, rather than to be unrelated to every process involved in neuroinflammation. Omeprazole illustrates this distinction: proton-pump inhibitors have experimentally demonstrated anti-inflammatory effects in activated human microglia and monocytic cells, including reduced inflammatory cytokine production and neurotoxicity, yet such observations do not establish omeprazole as a HAND treatment [45]. Such a relationship therefore functions as a hard negative, testing the distinction between broad biological adjacency and disease-specific therapeutic evidence.

## VII. System Operation and Computational Profile

### Offline Snapshot Construction

The measurements in this section use Integrated SHERLOCK, the complete configuration evaluated in Sections IV and V. Constructing a system snapshot proceeds from the integrated source records to the semantic graph, PTBG representations, and the trained predictor. Graph construction uses CPU processing, whereas PTBG representation learning and predictor training use two NVIDIA A100 GPUs. Table VII reports the corresponding runtimes. These operations are performed once for a fixed evidence snapshot and produce the compact artifacts used during query execution.

**TABLE VII.** Offline construction costs. Graph construction uses CPU processing and is estimated from retained stage timestamps; the training runtimes are measured. Each A100 GPU had 80 GB of memory.

| Stage | Runtime | Compute |
|---|---|---|
| Graph construction | about 2 h | CPU |
| PTBG training | 26.0 h | 2x NVIDIA A100 GPUs |
| Predictor training | 8.1 h | 2x NVIDIA A100 GPUs |

### Compact Inference Workflow

A query supplies two exact canonical biomedical terms or one fixed term and a candidate list. The inference layer resolves each term explicitly, reports unresolved terms, and preserves the input order. For every resolved pair, it retrieves the two entity embeddings and bounded samples of their adjacent predicate embeddings before applying the SHERLOCK predictor. Repeating this operation over a candidate list produces a ranked set of plausible relationships.

The inference package contains the PTBG embeddings, canonical term index, predicate neighborhood index, and SHERLOCK checkpoint shown in Figure 1. Query execution operates on these retained artifacts, which separate the compact scoring workflow from the complete semantic graph used during construction.

### Loaded Inference Performance

Table VIII reports the measured operating envelope after the inference components were loaded in memory. Each timed query includes term resolution, context construction, embedding retrieval, and predictor execution. A 32-thread AMD EPYC allocation supports CPU execution, while one NVIDIA A100 provides higher throughput and lower latency. A separate bounded probe reduced process memory from 86.4 GB to approximately 18 GB by memory mapping the embeddings, with a corresponding throughput cost.

**TABLE VIII.** Loaded Integrated SHERLOCK inference. Latency is median/p95 for heterogeneous singleton queries; throughput uses batches of 8,192 queries.

| Profile | Latency (ms) | Queries/s | RAM | VRAM |
|---|---|---|---|---|
| 32-thread CPU | 185 / 553 | 682 | 86.4 GB | – |
| A100 GPU | 6.3 / 7.9 | 8,907 | 86 GB | 4.1 GB |

### Snapshot Updates and Reproducibility

New source releases can be incorporated by constructing a new snapshot. Each retained snapshot records its source cutoff and binds the canonical term index, semantic graph, PTBG representations, predicate neighborhood index, and predictor checkpoint. Ranked outputs can therefore be associated with the evidence and model state that produced them, while subsequent source updates yield a distinct set of construction and inference artifacts.

## VIII. Conclusion

We presented SHERLOCK, a new generation system for biomedical hypothesis generation that connects heterogeneous evidence integration with large-scale representation learning and efficient query execution. By integrating MEDLINE, PubChem, and Open Targets, SHERLOCK brings publications, experimental observations, and curated relationships into a common computational framework. Its shared entity registry and semantic graph preserve distinctions among entity identities, asserted relationships, and supporting context, while retaining source provenance and temporal information. Separating graph construction and representation learning from query-time ranking makes this integrated evidence base accessible through retained embeddings and bounded neighborhood samples.

Our evaluation establishes complementary benefits in query coverage, ranking quality, and serving efficiency. Integration expands the scoreable vocabulary from 1.67 million to 3.61 million entities, and the expert-defined case study illustrates queries enabled by this broader coverage. Controlled retrospective temporal experiments show that literature-enriched representations improve aggregate ranking across three predictor families, although gains vary across evidence sources. The complete integrated system maintains competitive ranking on the shared vocabulary while extending the population of entities that can be queried. At the systems level, SHERLOCK supports a construction graph with 3.7 billion edges and achieves batched inference throughput of 8,907 scored pairs per second on a single NVIDIA A100 GPU.

These findings highlight a data engineering challenge central to computational scientific discovery: integration determines both the hypotheses a system can consider and the evidence available to prioritize them. Coverage, ranking quality, and execution cost therefore require explicit, separate measurement. Future work will investigate incremental evidence maintenance, source-adaptive use of context, and prospective evaluation with domain experts. Together, these directions build on SHERLOCK as a foundation for studying how heterogeneous scientific data can support broader, reproducible, and computationally practical hypothesis generation.

## References

[1] S. Spangler, Accelerating Discovery: Mining Unstructured Information for Hypothesis Generation. Chapman and Hall/CRC, 2015.

[2] J. Shin, S. Wu, F. Wang, C. De Sa, C. Zhang, and C. Ré, “Incremental knowledge base construction using deepdive,” in Proceedings of the VLDB Endowment International Conference on Very Large Data Bases, vol. 8, no. 11, 2015, p. 1310.

[3] J. H. Morris, K. Soman, R. E. Akbas, X. Zhou, B. Smith, E. C. Meng, C. C. Huang, G. Cerono, G. Schenk, A. Rizk-Jackson et al., “The scalable precision medicine open knowledge engine (spoke): a massive knowledge graph of biomedical information,” Bioinformatics, vol. 39, no. 2, p. btad080, 2023.

[4] S. Lobentanzer, P. Aloy, J. Baumbach, B. Bohar, V. J. Carey, P. Charoentong, K. Danhauser, T. Doğan, J. Dreo, I. Dunham et al., “Democratizing knowledge representation with biocypher,” Nature Biotechnology, vol. 41, no. 8, pp. 1056–1059, 2023.

[5] J. Sybrandt, I. Tyagin, M. Shtutman, and I. Safro, “Agatha: Automatic graph mining and transformer based hypothesis generation approach,” in Proceedings of the 29th ACM International Conference on Information & Knowledge Management, 2020, pp. 2757–2764.

[6] I. Tyagin, A. Kulshrestha, J. Sybrandt, K. Matta, M. Shtutman, and I. Safro, “Accelerating covid-19 research with graph mining and transformer-based learning,” in Proceedings of the AAAI Conference on Artificial Intelligence, vol. 36, no. 11, 2022, pp. 12 673–12 679.

[7] T. H. Cummings, J. Magagnoli, S. Sikirzhytskaya, I. Tyagin, I. Safro, M. D. Wyatt, M. Shtutman, and S. S. Sutton, “Exposure to angiotensin-converting enzyme inhibitors that cross the blood-brain barrier and the risk of dementia among people living with hiv,” AIDS (London, England), vol. 38, no. 15, p. 1999, 2024.

[8] A. Sikirzhytskaya, I. Tyagin, S. S. Sutton, M. D. Wyatt, I. Safro, and M. Shtutman, “Ai-based mining of biomedical literature: Applications for drug repurposing for the treatment of dementia,” Artificial Intelligence in Medicine, vol. 168, p. 103218, 2025.

[9] D. R. Swanson, “Fish oil, raynaud’s syndrome, and undiscovered public knowledge,” Perspectives in biology and medicine, vol. 30, no. 1, pp. 7–18, 1986.

[10] N. R. Smalheiser and D. R. Swanson, “Using arrowsmith: a computer-assisted approach to formulating and assessing scientific hypotheses,” Computer methods and programs in biomedicine, vol. 57, no. 3, pp. 149–153, 1998.

[11] M. Weeber and P. Bruza, “Literature-based discovery,” Information Science and, 2008.

[12] S. Henry and B. T. McInnes, “Literature based discovery: models, methods, and trends,” Journal of biomedical informatics, vol. 74, pp. 20–32, 2017.

[13] E. Cesario, C. Comito, and E. Zumpano, “A survey of the recent trends in deep learning for literature based discovery in the biomedical domain,” Neurocomputing, vol. 568, p. 127079, 2024.

[14] A. K. Alkan, S. Sourav, M. Jablonska, S. Astarita, R. Chakrabarty, N. Garuda, P. Khetarpal, M. Pióro, D. Tanoglidis, K. G. Iyer, M. S. Polimera, M. J. Smith, T. Ghosal, M. Huertas-Company, S. Kruk, K. Schawinski, and I. Ciuca, “A survey on hypothesis generation for scientific discovery in the era of large language models,” 2025. [Online]. Available: https://arxiv.org/abs/2504.05496

[15] S. Spangler et al., “Automated hypothesis generation based on mining scientific literature,” in Proceedings of the 20th ACM SIGKDD, 2014, pp. 1877–1886.

[16] J. Sybrandt, M. Shtutman, and I. Safro, “Moliere: Automatic biomedical hypothesis generation system,” in Proceedings of the 23rd ACM SIGKDD, ser. KDD’17. New York, NY, USA: ACM, 2017, pp. 1633–1642. [Online]. Available: http://doi.acm.org/10.1145/3097983.3098057

[17] I. Tyagin, A. Kulshrestha, J. Sybrandt, K. Matta, M. Shtutman, and Safro, “Accelerating COVID-19 research with graph mining and transformer-based learning,” in Proceedings of the AAAI Conference on Artificial Intelligence, 2022.

[18] I. Tyagin, S. Valipour, A. Sikirzhytskaya, M. Shtutman, and Safro, “Biomedical hypothesis explainability with graph-based context retrieval,” in Proceedings of the 10th Machine Learning for Healthcare Conference, ser. Proceedings of Machine Learning Research, vol. 298. PMLR, 2025. [Online]. Available: https://proceedings.mlr.press/v298/tyagin25a.html

[19] J. Baek, S. K. Jauhar, S. Cucerzan, and S. J. Hwang, “Researchagent: Iterative research idea generation over scientific literature with large language models,” in Proceedings of the 2025 conference of the nations of the Americas chapter of the association for computational linguistics: human language technologies (volume 1: long papers), 2025, pp. 6709–6738.

[20] J. Gottweis, W.-H. Weng, A. Daryin, T. Tu, P. Sirkovic, A. Myaskovsky, G. Glowaty, F. Weissenberger, A. Orlandi, D. Popovici et al., “Accelerating scientific discovery with co-scientist,” Nature, pp. 1–3, 2026.

[21] J. Freeman, R. J. Millikin, L. Xu, I. Sharma, B. Moore, C. Lock, K. Shine George, A. Bal, C. Mohanty, and R. Stewart, “Skim-gpt: combining biomedical literature-based discovery with large language model hypothesis evaluation,” BMC bioinformatics, vol. 27, no. 1, p. 16, 2025.

[22] P. Chandak, K. Huang, and M. Zitnik, “Building a knowledge graph to enable precision medicine,” Scientific data, vol. 10, no. 1, p. 67, 2023.

[23] K. Huang, P. Chandak, Q. Wang, S. Havaldar, A. Vaid, J. Leskovec, G. N. Nadkarni, B. S. Glicksberg, N. Gehlenborg, and M. Zitnik, “A foundation model for clinician-centered drug repurposing,” Nature Medicine, vol. 30, no. 12, pp. 3601–3613, 2024.

[24] U. Akujuobi, P. Kumari, J. Choi, S. Badreddine, K. Maruyama, S. K. Palaniappan, and T. R. Besold, “Link prediction for hypothesis generation: an active curriculum learning infused temporal graph-based approach,” Artificial Intelligence Review, vol. 57, no. 9, p. 244, 2024.

[25] T. R. Besold, U. Akujuobi, P. Sanchez, A. Toniato, K. Maruyama, J. Choi, S. Badreddine, F. Gifford, D. Evans-Yamamoto, S. K. Palaniappan, M. Ferrer, K. Nagano, I. Rossell, T. Joy, H. ElShazly, C. Iliopoulou, C. Wehner, T. Thanapalasingam, S. Nunes, P. G. Cotovio, P. Wurman, P. Stone, H. Kitano, and M. Spranger, “Hakken: Predicting future discoveries to fill the gaps in today’s knowledge,” 2026. [Online]. Available: https://arxiv.org/abs/2609.04494

[26] M. Yetisgen-Yildiz and W. Pratt, “Evaluation of literature-based discovery systems,” in Literature-based discovery. Springer, 2008, pp. 101–113.

[27] J. Sybrandt, M. Shtutman, and I. Safro, “Large-scale validation of hypothesis generation systems via candidate ranking,” in IEEE International Conference on Big Data, Big Data 2018, Seattle, WA, USA, December 10-13, 2018, N. Abe, H. Liu, C. Pu, X. Hu, N. Ahmed, M. Qiao, Y. Song, D. Kossmann, B. Liu, K. Lee, J. Tang, J. He, and J. Saltz, Eds. IEEE, 2018, pp. 1494–1503. [Online]. Available: 10.1109/BigData.2018.8622637

[28] E. Moreau, “Literature-based discovery: addressing the issue of the subpar evaluation methodology,” Bioinformatics, vol. 39, no. 2, p. btad090, 2023.

[29] I. Tyagin and I. Safro, “Dyport: dynamic importance-based biomedical hypothesis generation benchmarking technique,” BMC bioinformatics, vol. 25, no. 1, p. 213, 2024.

[30] National Library of Medicine, “About MEDLINE,” 2025, accessed: 2026-09-08. [Online]. Available: https://www.nlm.nih.gov/medline/medlineoverview.html

[31] H. Kilicoglu, G. Rosemblat, M. Fiszman, and D. Shin, “Broad-coverage biomedical relation extraction with semrep,” BMC bioinformatics, vol. 21, no. 1, p. 188, 2020.

[32] Y. Wang, J. Xiao, T. O. Suzek, J. Zhang, J. Wang, Z. Zhou, L. Han, K. Karapetyan, S. Dracheva, B. A. Shoemaker et al., “Pubchem’s bioassay database,” Nucleic acids research, vol. 40, no. D1, pp. D400–D412, 2012.

[33] S. Kim, T. Cheng, S. He, P. A. Thiessen, Q. Li, A. Gindulyte, and E. E. Bolton, “Pubchem protein, gene, pathway, and taxonomy data collections: bridging biology and chemistry through target-centric views of pubchem data,” Journal of molecular biology, vol. 434, no. 11, p. 167514, 2022.

[34] L. Zaslavsky, T. Cheng, A. Gindulyte, S. He, S. Kim, Q. Li, P. Thiessen, B. Yu, and E. E. Bolton, “Discovering and summarizing relationships between chemicals, genes, proteins, and diseases in pubchem,” Frontiers in Research Metrics and Analytics, vol. 6, p. 689059, 2021.

[35] G. Koscielny, P. An, D. Carvalho-Silva, J. A. Cham, L. Fumis, R. Gasparyan, S. Hasan, N. Karamanis, M. Maguire, E. Papa et al., “Open targets: a platform for therapeutic target identification and validation,” Nucleic acids research, vol. 45, no. D1, pp. D985–D994, 2017.

[36] A. Grover and J. Leskovec, “Node2vec: Scalable feature learning for networks,” in Proceedings of the 22nd ACM SIGKDD International Conference on Knowledge Discovery and Data Mining, ser. KDD’16. New York, NY, USA: Association for Computing Machinery, 2016, p. 855–864. [Online]. Available: 10.1145/2939672.2939754

[37] W. Hamilton, Z. Ying, and J. Leskovec, “Inductive representation learning on large graphs,” Advances in neural information processing systems, vol. 30, 2017.

[38] J. Cheng, M. Marone, O. Weller, D. Lawrie, D. Khashabi, and B. Van Durme, “Dated data: Tracing knowledge cutoffs in large language models,” arXiv preprint 2403.12958, 2024.

[39] R. J. Ellis, M. J. Marquine, M. Kaul, J. A. Fields, and J. C. M. Schlachetzki, “Mechanisms underlying HIV-associated cognitive impairment and emerging therapies for its management,” Nature Reviews Neurology, vol. 19, no. 11, pp. 668–687, 2023.

[40] A. N. Ewens, A. Pilski, S. D. Hastings, C. Krook-Magnuson, S. M. Graves, E. Krook-Magnuson, and S. A. Thayer, “Levetiracetam prevents neurophysiological changes and preserves cognitive function in the human immunodeficiency virus (HIV)-1 transactivator of transcription transgenic mouse model of HIV-associated neurocognitive disorder,” Journal of Pharmacology and Experimental Therapeutics, vol. 391, no. 1, pp. 104–118, 2024.

[41] Y. Zheng, M. Huang, R. M. Maragakis, P. Pietri, Y. Su, J. Alt, Y. Wu,C. Finney, D. E. Peters, X. Zhu, R. Rais, and B. S. Slusher, “Targeting NAAG metabolism restores cognition and synaptic integrity in EcoHIV-infected mice,” Neurotherapeutics, vol. 23, no. 1, p. e00782, 2026, published online November 6, 2025.

[42] T. H. Cummings, J. Magagnoli, S. Sikirzhytskaya, I. Tyagin, I. Safro, M. D. Wyatt, M. Shtutman, and S. S. Sutton, “Evaluating the impact of blood-brain barrier-penetrant ACE inhibitors on HIV-associated neurocognitive disorders,” Journal of Acquired Immune Deficiency Syndromes, vol. 101, no. 6, pp. 663–670, 2026.

[43] S. A. Cross, D. R. Cook, A. W. S. Chi, P. J. Vance, L. L. Kolson, B. J. Wong, K. L. Jordan-Sciutto, and D. L. Kolson, “Dimethyl fumarate, an immune modulator and inducer of the antioxidant response, suppresses HIV replication and macrophage-mediated neurotoxicity: a novel candidate for HIV neuroprotection,” The Journal of Immunology, vol. 187, no. 10, pp. 5015–5025, 2011.

[44] X. He, W. Yang, Z. Zeng, Y. Wei, J. Gao, B. Zhang, L. Li, L. Liu, Y. Wan, Q. Zeng, Z. Gong, L. Liu, H. Zhang, Y. Li, S. Yang, T. Hu, L. Wu, E. Masliah, S. Huang, and H. Cao, “NLRP3-dependent pyroptosis is required for HIV-1 gp120-induced neuropathology,” Cellular & Molecular Immunology, vol. 17, no. 3, pp. 283–299, 2020.

[45] S. Hashioka, A. Klegeris, and P. L. McGeer, “Proton pump inhibitors exert anti-inflammatory effects and decrease human microglial and monocytic THP-1 cell neurotoxicity,” Experimental Neurology, vol. 217, no. 1, pp. 177–183, 2009.

